# AppA Q63E challenges the paradigm of light-state mimicry in BLUF photoreceptors

**DOI:** 10.64898/2026.11.29.769969

**Authors:** Prithwiraj Kirtania, Szilvia Barkó, Nikolett Kis-Bicskei, Bálint Bécsi, András Lukács, Elek Telek

## Abstract

The blue-light photoreceptor AppA regulates photosynthesis gene expression in *Rhodobacter sphaeroides* through interactions with the transcriptional repressor PpsR. Although the AppA Q63E mutant is used as a mimic of the light-adapted state, its relationship to the native photoactivated protein remains unclear. Here, we investigated the effects of the Q63E substitution on AppA–PpsR complex using isothermal titration calorimetry, differential scanning calorimetry, Förster resonance energy transfer, fluorescence anisotropy, and electrophoretic mobility shift assays.

Calorimetric analyses showed that AppA Q63E retains PpsR-binding activity with an affinity comparable to that of light-adapted AppA C20S, but exhibits a markedly altered thermodynamic signature and reduced thermal stability, indicating substantial reorganization of intermolecular contacts between AppA and PpsR. FRET measurements revealed an absence of detectable energy transfer in the AppA Q63E–PpsR complex despite preserved binding, suggesting a distinct intermolecular arrangement and increased conformational heterogeneity. Functional studies demonstrated that photoactivation of AppA C20S partially restored the DNA-binding activity of PpsR without dissociation of the AppA–PpsR complex, supporting a mechanism based on conformational remodeling rather than complex disruption. In contrast, the Q63E variant exerted a stronger inhibitory effect on PpsR–DNA binding than dark-adapted AppA C20S, while EMSA experiments of Q63E showed only partial similarity to the photoactivated state.

Comprehensively, these results suggest that the Q63E substitution does not faithfully reproduce the native light-adapted state of AppA. Instead, it possess a structurally distinct and highly dynamic conformational ensemble, providing new insight into AppA-mediated photoregulation and the role of light-induced conformational changes in controlling PpsR activity.

## Introduction

AppA–PpsR complex is known as a central redox/light-responsive antirepressor–repressor system controlling photosynthesis gene expression by inhibiting the transcription of DNA. Moreover, the complex proposed to function as an oxygen-dependent transcriptional rheostat, tuning the transcription of photosynthesis genes as a response to changing oxygen concentration (1). AppA–PpsR protects the cell from photooxidative damage by preventing the expression of the photosynthetic apparatus at high-oxygen-level conditions, and at intense light conditions combined with low and intermediate oxygen levels (2–5).

AppA flavoprotein functions as an antirepressor of photosynthesis gene expression, consisting of an N-terminal blue-light-using flavin (BLUF) domain (6–8), a four-helix bundle (4HB) domain, an oxygen-sensing containing heme instead of cobalamin (SCHIC) domain and a C-terminal cysteine-rich region (Figure 1A and C) (1, 9, 10). The light-adapted state of AppA undergoes rearrangement of H-bonds in the BLUF domain around the FAD supposed to be associated with conformational changes involving its β5 strand (11). Heme was established as a critical regulator for light and redox control of the AppA–PpsR system. It was demonstrated that heme binds to the AppA SCHIC domain at His^284^ more effectively in the dark, where it significantly shortens the BLUF photocycle from ∼15 to ∼4 minute, thereby pushes AppA towards its dark-adapted state and also affected by the redox state of the disulfide bridge located in the Cys-rich carboxyl-terminal region (10). AppA is proposed to integrate the two stimuli, light and redox state through its BLUF and SCHIC domains, respectively. Moreover, AppA transmits this regulatory signal to PpsR via its 4HB and SCHIC domains (Figure 1E), which function as a structurally integrated unit mediating PpsR binding and inhibition (2, 9).

**Figure 1.**
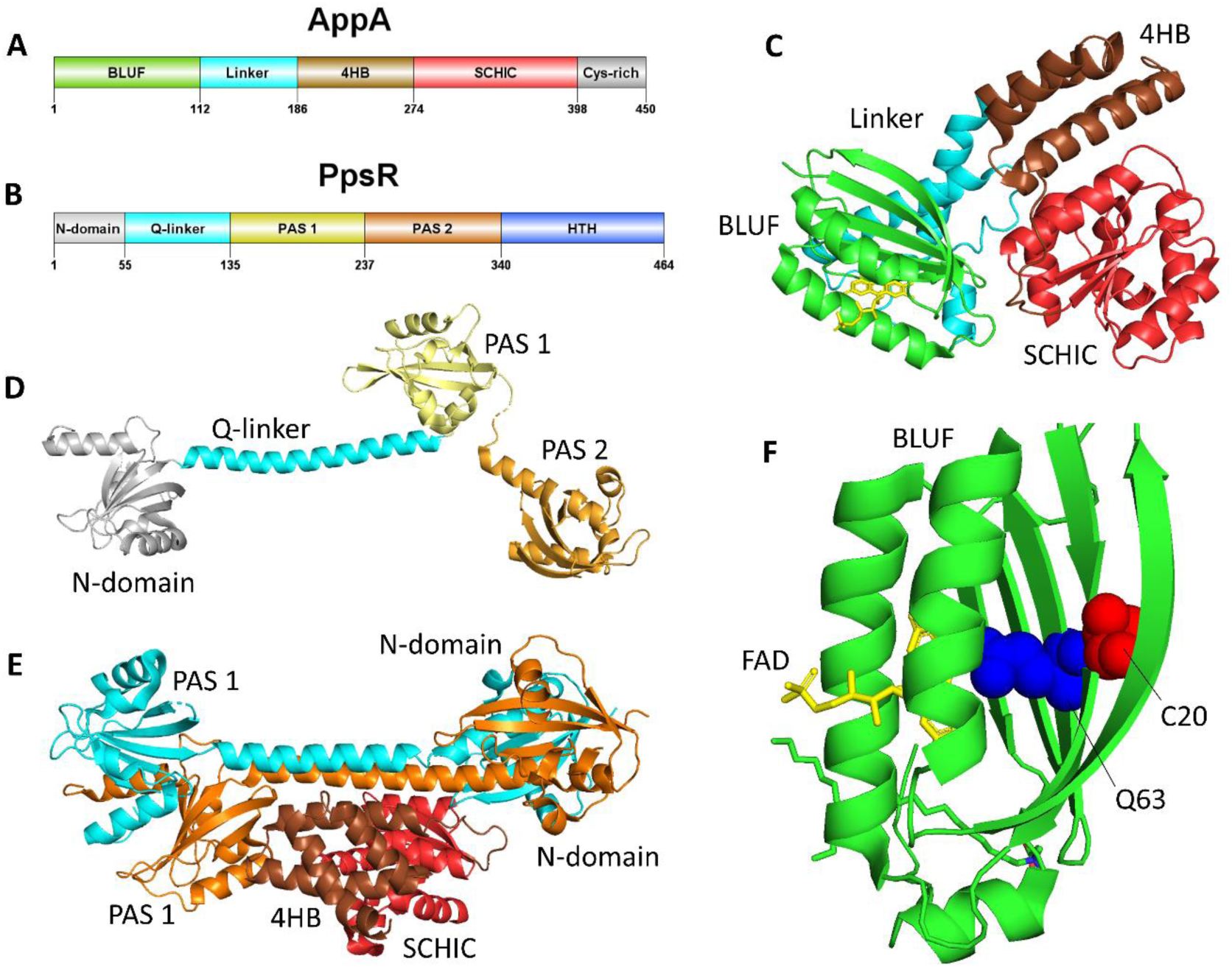
(**A**) Domain structure of full length AppA showing the BLUF (green), the linker region (cyan), the 4HB (brown), the SCHIC (red) and the Cys-rich (grey) domains. (**B**) Domain structure of PpsR showing the N (gray), Q-linker (cyan), PAS1 (dirt yellow), PAS2 (light brown), and HTH (blue) domains. (**C**) Structure of AppA ΔC (without Cys-rich region) (PDB: 4hh1) showing the BLUF domain (green), the linker region (cyan), the 4HB domain (brown) and the SCHIC domain (red). (**D**) Structure of one monomer of the dimeric PpsR (PDB: 4hh2). displaying N-domain (grey), Q-linker (cyan), PAS 1 (paleyellow) and PAS 2 (bright organge) without the HTH domain. (**E**) Structure of the AppA-PpsR_2_ core complex (PDB: 4hh3) showing the N and PAS1 domain of PpsR (monomer 1, cyan, and monomer 2, orange), as well as the 4HB (brown) and SCHIC domain of AppA (red) responsible for PpsR interaction. (**D**) Close-up view of the structure pf AppA ΔC BLUF (PDB: 4hh1) showing FAD (yellow) and positions of the C20 (red) and Q63 (blue) residues. C20 and Q63 replaced by serine and glutamate in the C20S and Q63E mutants, respectively, are located on the β5 strand in the close proximity of the FAD chromophore.

PpsR is a multi-domain protein and known as an oxygen- and light-dependent repressor of bacteriochlorophyll, carotenoid, and heme biosynthesis genes and puc operons (12). PpsR consists of three PAS domains (N-terminal N-domain, PAS1 and PAS2) (13, 14), a glutamine-rich region (Q-linker), and a helix-turn-helix (HTH) domain (Figure 1B and D) that interacts with the palindromic DNA (15). PpsR exists in an oligomeric state as either a dimer (14) or a tetramer in a dynamic dimer-tetramer equilibrium (16). The crystal structure of PpsR revealed a tetrameric assembly composed of two head-to-tail PpsR dimers (PpsR_2_). Both, the N-terminal and PAS1 domains form homodimers, whereas the α-helical Q-linkers assemble into a coiled-coil structure that mediates interactions with the PAS2 domains of a second PpsR dimer, leading to tetramer formation (17). PpsR interacts with a 70-bp (puc I) DNA fragment of the *R. sphaeroides* puc promoter displays a K_D_ of 0.9 µM cooperative binding (6, 17). Active-site titration data and truncated PpsR contructs have revealed a 1:8 stoichiometry of DNA:PpsR binding (14, 16, 17). AppA interacts with a PpsR dimer forming an inactive AppA–PpsR_2_ complex under dark conditions. In case of the inactive complex DNA cannot bind to PpsR. In light-adapted state, the complex dissociates due to the conformational changes of the AppA BLUF (6), and PpsR can interact with DNA, although recent studies have argued against these hypothesis (17).

To dissect the molecular mechanisms governing AppA–PpsR regulation, several AppA variants have been employed as mechanistic probes. Among these, the C20S and Q63E mutations have proven particularly. Cys^20^ (C20) is located within the N-terminal BLUF domain in close proximity to the flavin-binding pocket (Figure 1F, red spheres) and has frequently been used to probe structural models of BLUF signaling and the light-induced rearrangement of the hydrogen-bonding network surrounding FAD (18, 19). Substitution of Cys^20^ by serine alters the local environment of the chromophore and has been utilized to investigate signal propagation from the flavin-binding site to the protein surface (20).

In contrast, the Q63E mutation (Figure 1F, blue spheres) directly targets the conserved Gln^63^ (Q63) residue central to BLUF photochemistry. Photoactivation of AppA has been proposed to involve a rearrangement of the hydrogen-bonding network around FAD accompanied by sub-picosecond tautomerization of Gln^63^, generating the signaling state of the BLUF domain. Since glutamate mimics the hydrogen-bonding pattern proposed for the light-induced Q63 state, it has been widely regarded as a constitutively light-state mimic, and thus represents a valuable model for investigating the structural and functional consequences of AppA photoactivation in the absence of blue-light illumination.

Previous studies demonstrated that the Q63E mutant exhibits a permanent red-shifted absorption spectrum, altered fluorescence properties, NMR signatures characteristic of the signaling state, and an inability of full-length AppA to bind the PpsR repressor, indicating that the protein is effectively locked in a pseudo-light-excited conformation (21). Other studies by the Bauer group also demonstrated that Q63E adopt a light-state-like conformation forming a ternary complex of AppA–PpsR–DNA, however, no crystal structure of the AppA Q63E was published (17). This interpretation is further supported by observations in other BLUF-domain photoreceptors. The analogous Q48E substitution in the BLUF-regulated photoactivatable adenylate cyclase OaPAC locks the enzyme in a constitutively active lit-state conformation, resulting in continuous enzymatic activity that is decoupled from blue-light absorption (22).

Despite the widespread use of AppA Q63E as a light-state mimic, it remains unclear whether the it faithfully reproduces the structural and functional consequences of native photoactivation, particularly at the AppA–PpsR binding interface. Therefore, assessing how the Q63E substitution affects AppA–PpsR complex formation is essential for validating its use as a surrogate of the naturally light-adapted state and for understanding the molecular mechanism of AppA-mediated regulation of PpsR.

## Materials and Methods

### Protein constructs

Two AppA variants were used in this study besides full length PpsR. Both AppA constructs lack the C-terminal Cys-rich region (Δc, residues 398–450) and carry the C20S substitution, while the latter additionally contains the Q63E substitution, namely AppA Δc-C20S and AppA Δc-C20S-Q63E, respectively. For simplicity, AppA constructs are hereafter referred to as C20S and Q63E. The C-terminal Cys-rich region of AppA was removed to minimize potential redox-dependent effects associated with cysteine thiol groups, including disulfide bond formation and protein aggregation. In addition to removing the Cys-rich region, the C20S substitution was introduced to minimize potential side reactions involving the remaining cysteine thiol group. Replacing cysteine with serine additionally eliminates the reactive thiol at position 20, potentially reducing unwanted disulfide bond formation and protein aggregation. Thereby, further improving AppA protein stability during purification and subsequent biophysical measurements.

### Protein expression and purification

The encoding *R. sphaeroides* mutant AppA C20S, Q63E (1–398) and full-length PpsR (residues 1-464) were inserted into a pET-15b vector (Novagen) containing an N-terminal His_6_-tag under control of a T7 promoter. A TEV site (GAAAACCTGTATTTTCAGGGC) was incorporated between the N-terminal His_6_-tag and the coding sequences using the NEBuilder HIFI DNA Assembly Cloning Kit (NEB) in order to cleave the His_6_-tag. All constructs were verified by DNA sequencing. Protein expression was performed using BL21 (DE3) and (DE3 pLys) *E. coli* competent cells for AppA mutants and PpsR, respectively. A single colony for each construct was used to inoculate 10 mL of Luria broth (LB) medium containing 10 μg/mL ampicillin. This culture was incubated at 37°C overnight and was then used to inoculate 1 L of LB/ampicillin medium in a 4-L flask. The 1-L culture was incubated at 30°C until the optical density 600 (OD_600_) reached 0.4–0.5, after which the temperature was decreased to 18°C for 30 min followed by addition of 0.8 mM (0.2 mM for AppA contructs) isopropyl-β-D-1-thiogalactopyranoside (IPTG) to induce protein expression. Then, protein expression were performed onvernight, and both, the expression and purification of AppA contructs were performed in the dark. The cells were harvested by centrifugation (6000 rcf, 4°C) and stored at −20°C. The cell pellet was then resuspended in 40 mL of lysis buffer with 0.2 mM phenylmethylsulfonyl fluoride (PMSF), DNase, protease inhibitor cocktail, and lysozyme. The cells were lysed by sonication and cell debris was removed by centrifugation (39,000 rcf, 1 h). In the case of AppA constructs, the supernatant was incubated with excess flavin adenine dinucleotide (FAD) for 45 min on ice in the dark. The supernatant was loaded onto a Ni-NTA (Qiagen) column, which was washed with Lysis/wash buffer containing 20 mM imidazole, and the protein was eluted using 200 mM imidazole. The fractions containing proteins were pooled together, dialyzed, and treated overnight with TEV protease to cleave the His_6_-tag. PpsR was loaded onto a HiTrap heparin column and eluted with a NaCl gradient.

All proteins were purified to homogeneity using size-exclusion chromatography (Superdex-200) and the purity of the final preparations was assessed by SDS-PAGE. Protein concentrations were measured by absorption photometry to obtain the final concentration of proteins. Since bound FAD has absorption at 280 and 445 nm, the concentrations were measured and corrected with the absorption of the FAD at 280 nm.

The following buffers were used for each protein: for AppA C20S and Q63E, lysis/wash buffer (20 mM Tris, 300 mM NaCl, 20 mM imidazole, 10% glycerol, pH 8.0), elution buffer (20 mM Tris, 300 mM NaCl, 200 mM imidazole, 10% glycerol, pH 8.0), dialysis buffer (20 mM TRIS, 150 mM NaCl, 10% glycerol, pH 8.0); For PpsR, lysis/wash buffer (50 mM Tris, 300 mM NaCl, 20 mM imidazole, 10% glycerol, pH 8.0), elution buffer (20 mM Tris, 300 mM NaCl, 200 mM imidazole, 10% glycerol, pH 8.0), dialysis buffer (20 mM TRIS, 150 mM NaCl, 10% glycerol, 1 mM EDTA, 1 mM DTT, pH 8.0), gel filtration buffer (20 mM TRIS, 150 mM NaCl, 10% glycerol, pH 8.0).

### Protein and DNA labeling

AppA C20S and Q63E were fluorescently labeled by Alexa Fluor® C5 568 maleimide (Alexa568, Invitrogen), while PpsR with Alexa Fluor® C5 532 maleimide (Alexa532, Invitrogen) according to the following protocol for FRET measurements. Alexa 568 and 532 dye were added at five-fold molar excess to protein solutions while stirring in β-mercaptoethanol-free buffer (20 mM TRIS, 150 mM NaCl, 10% glycerol, pH 8.0). The protein samples were incubated overnight at 4°C and the labeling reaction was terminated by adding 10 mM β-mercaptoethanol. The solution was added to desalting coloumn to get rid of the unbound dyes and eluted by using the above-mentioned buffer solution (20 mM TRIS, 150 mM NaCl, 10% glyecerol, pH 8.0). The fluorescently labeled proteins were concentrated using Amicon ® Ultra – 30K centrifugal filters (Merck Millipore) and finally centrifuged (13.000 rpm, 10 min, 4 °C) for cleaning. The Alexa-labeled protein concentrations were measured and corrected with the absorption of the dye at 280 nm.

In addition, 66 bp double-stranded DNA probes which have been used in previous study (11) were prepared by annealing two complementary, chemically synthesized single-stranded oligonucleotides (Thermo Fisher Scientific, Hungary). The 66 bp forward and reverse oligos were 5’-CAAAACGGCCTTGTCAGCCAACAGTGACATTGAATCTGTCAGCGCAATGTGACACCCATAATGCG-3’ (DNA forward) and 5’-CGCATTATGGGTGTCACATTGCGCTGACAGATTCAATGTCACTGTTGGCTGACAAGGCCGTTTTGG-3’ (DNA reversed), respectively. The 5′ end of the forward oligonucleotide was labeled with Alexa Fluor® 647 NHS Ester by the manufacturer, while the complementary 3’ reverse oligonucleotide was supplied unlabeled. The two oligonucleotides were solubilized in standard TE buffer (10 mM Tris-HCl, 1 mM EDTA, pH 8.0) and subsequently annealed in-house by PCR-based annealing to obtain the fluorescently labeled double-stranded Alexa 647–DNA probes.

### Isothermal Titration Calorimetry (ITC)

Isothermal titration calorimetry (ITC) experiments were performed with MicroCal ITC200 instrument. AppA C20S, Q63E and PpsR proteins were under identical buffer condition (20 mM Tris, 150 mM NaCl, 10% glycerol, pH 8.0). Prior to measurements, PpsR (1.8 μM) were transferred into the sample cell of the calorimeter while the reference cell was filled with the buffer. AppA mutants (26.2 μM) in the assay was applied to the syringe and 2 μL aliquot (19 times) was injected into the cell at a stirring rate of 300 rpm at 25 °C. The reference power was 5 μcal/s. To maintain the light-adapted state of AppA C20S a continuous blue-light illumination was provided by a 455 nm royal-blue collimated LED lamp (Thorlabs). The applied power of the lamp was 8 mW for the experiments.

The titration data were analyzed with MicroCal ITC-Origin software using one set of site model to obtain binding parameters of protein–protein interaction. Data were plotted by using Origin® 2022b software (OriginLab Corporation, Northampton, USA).

### Differential Scanning Calorimetry (DSC)

Differential Scanning Calorimetry was performed to measure the thermal stability of 1 mg/ml of AppA C20S, Q63E and 2 mg/ml of PpsR separetly, and in complex by using 1:2 mg/ml AppA:PpsR_2_ concentration (stochiometry 1:2) with a SETARAM Micro DSC-III calorimeter. The measurements were performed in the range of 20–100 °C with a heating rate of 0.3 K/min. The samples and the reference (20 mM TRIS, 150 mM NaCl, 10% glyecerol, pH 8.0; buffer of the samples) were balanced with a precision of ± 0.05 mg to avoid corrections with the heat capacity of the vessels. A second thermal scan of the denatured sample was measured for baseline correction. The analysis of the melting temperature (T_m_), the calculation of calorimetric enthalpy (ΔH_cal_) as well as the change in entropy (ΔS) were performed by using Origin® 2022b software (OriginLab Corporation, Northampton, USA).

### Förster Resonance Energy Transfer (FRET) experiments

Fluorescence emission spectra were obtained with a Horiba Jobin Yvon Fluorolog spectrofluorometer. Excitation wavelength was set to λ_exc_=532 nm, fluorescence emission was measured in the range of λ_em_= 545-700 nm. The applied slit width was set at 5 nm for both, the excitation and the emission side. Unless otherwise indicated, all fluorescence spectra were measured in the dark at 22 °C in a 10 mm x 1 mm quartz cuvette. Experimentally the FRET efficiency can be determined either from the decrease of the donor intensity or the increase of the acceptor intensity. To maintain AppA C20S in its photoactivated state during FRET measurements, a continuous blue-light illumination (P= 8 mW) was provided by a 455 nm royal-blue collimated LED lamp (Thorlabs).

FRET efficiency was measured applying the acceptor enhancement approach, as described previously (23), by measuring the intensity enhancement of the acceptor due to the resonance energy transfer; FRET efficiency is calculated by equation (1).

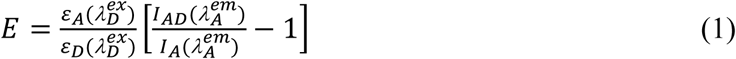

Where 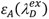 and 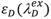 are the extinction coefficients of the acceptor and donor at the donor excitation wavelength 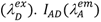 and 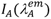 are the acceptor intensity in the presence and the absence of the donor, respectively. Data were plotted by using Origin® 2022b software (OriginLab Corporation, Northampton, USA).

### Steady-state anisotropy measurements

The steady-state anisotropy of 1 μM Alexa647–DNA was measured to study the influence of AppA variants on the interaction between PpsR and DNA. The measurements were performed using HORIBA Jobin Yvon Fluorolog 3.22 spectrofluorometer (HORIBA Scientific) (λ_ex_= 578 nm, λ_em_= 601 nm). For measuring the light state of AppA C20S–PpsR and Alexa647–DNA interaction, a constant blue-light illumination (P= 8 mW) was used by a royal blue (455 nm) collimated LED lamp (Thorlabs). We analyzed the data with Origin 2022b software (OriginLab Corporation, Northampton, USA). The anisotropy data were evaluated with the quadratic binding equation (by using Equation 2):

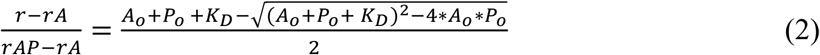

where A_0_ and P_0_ are the total Alexa 647–DNA and PpsR concentrations, respectively, r_A_ is the steady-state anisotropy of Alexa647–DNA, r_AP_ is the steady-state anisotropy of Alexa647–DNA at a saturating amount of PpsR concentration, and *K_D_* is the dissociation equilibrium constant of the DNA–PpsR complex.

### Electrophoretic Mobility Shift Assay (EMSA)

The 66 bp DNA probes were created by renaturing artificially synthesized oligos (ThermoFisher Scientific Hungary) synthesis service, as previously mentioned. The *R. sphaeroides* puc promoter region, which encompasses the two palindromic sequences required for PpsR binding, has been used previously in EMSA studies (17). The DNA probes were solubilized in standard TE buffer (10 mM Tris-HCl, 1 mM EDTA, pH 8.0) and equimolar concentration (10 μM) of each probe was heated to 95 °C for 5 minute and gradually cooled down to 25°C using a thermal cycler to form the double stranded DNA probe. The EMSA was performed using 7% TGE (Tris-glycine-EDTA) gels by adding 50 mM Tris, 380 mM glycine and 1mM EDTA (pH= 9.0) as running buffer. The gels were run at 4 °C for 70 min at 10 V/cm. Gels were stained with Gel Green (Biotium) for DNA visualization and proteins were stained with Coomassie blue staining using standard protocols. DNA binding reactions were performed using 20 nM DNA and buffer comprised of 20 mM Tris, 150 mM NaCl, 0.01 mg/ml BSA and 15% glycerol at pH= 8.0. Both, for dark- and light-adapted conditions, DNA and protein mixtures were kept for 20-minute at room temperature before loading onto the gels. For maintaining the light state of AppA C20S–PpsR and DNA interaction, the reaction as well as the gels were run using a constant illumination by a royal blue (455 nm) collimated LED lamp (Thorlabs). The applied power of the lamp was 8 mW for the experiments.

## Results and Discussion

### AppA Q63E retains binding to PpsR despite altered interaction thermodynamics

ITC experiments were performed to study the thermodynamic properties of the complex formation between AppA and PpsR. The measurements revealed that AppA C20S interacts with PpsR with a K_D_ of 0.25 ± 0.05 µM, which is within the range typically observed for stable regulatory protein-protein complexes (24, 25). Moreover, the thermodynamic parameters of the interaction were the following: ΔH= -16 360 ± 806.0 cal/mol and the ΔS= -24.7 cal/mol/deg (Fig. 2A, Table 1). In addition, we tested the complex formation of the light-adapted state of AppA C20S and PpsR upon blue light illumination. Our results showed that light-state of C20S interacts with PpsR, however the affinity was ∼5-fold weaker (K_D_= 1.28 ± 0.64 µM). The thermodynamic parameters of the interaction, such as the binding enthalpy markedly decreased (ΔH= -8194 ± 1539 cal/mol) and the binding entropy as well (ΔS= -0.528 cal/mol/deg) suggesting light-induced conformational changes that may increased the structural flexibility of AppA C20S upon binding to PpsR (Fig. 2B, Table 1).

**Figure 2.**
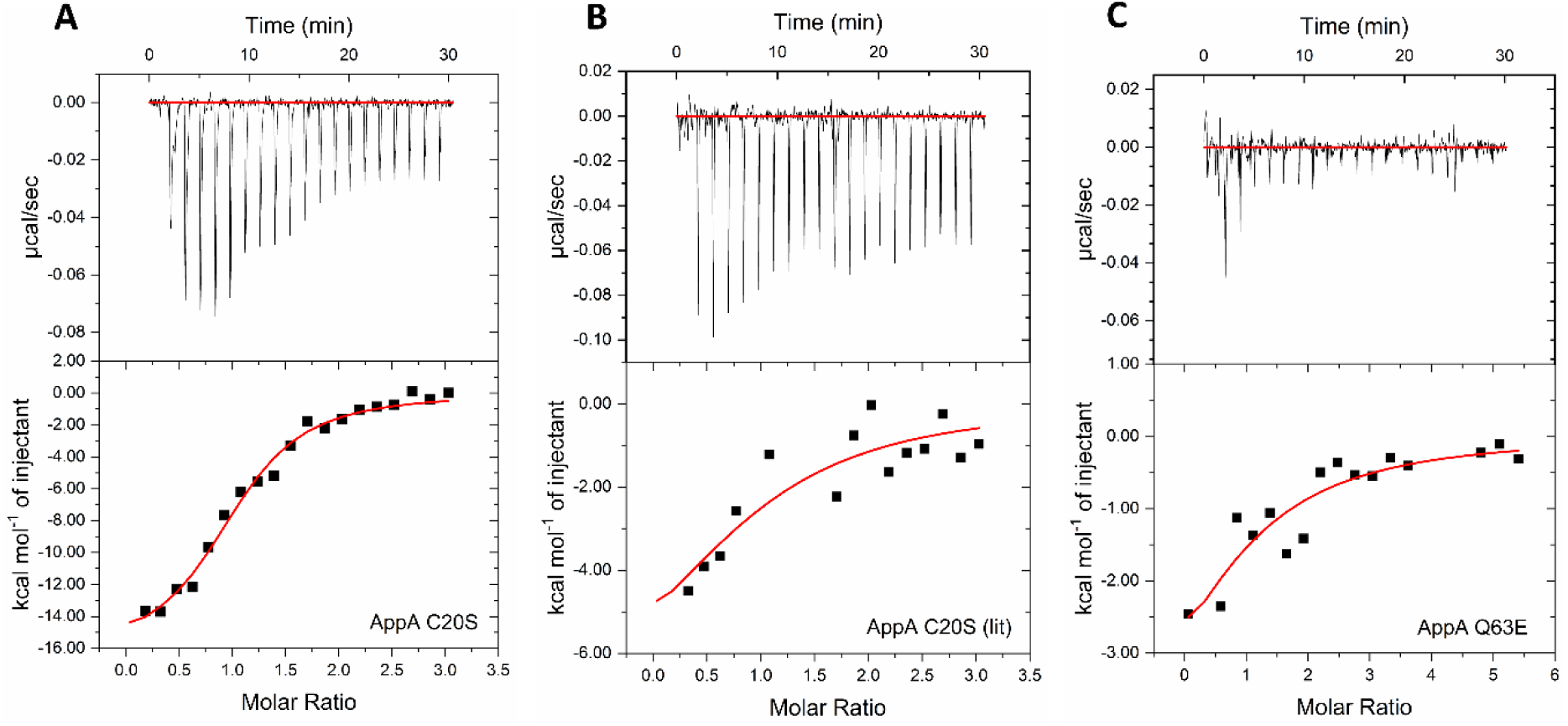
Thermodynamic properties of the interaction between AppA mutants and PpsR measured by ITC. (**A**) AppA C20S + PpsR, (**B**) AppA C20S + PpsR in the presence of blue-light illumination and (**C**) light-state mimic of AppA Q63E + PpsR. The top panel shows the raw data of ITC measurement, where the area of each injection peak is equal to the total heat released from that injection. On the bottom panel, the integrated heat is plotted as a function of the molar ratio of AppA mutants added to PpsR in the cell, which resulted in a complete binding isotherm for the interaction obtained. PpsR concentration was 1.8 μM, while 26.2 μM AppA mutants were applied to the syringe, and 2-μL aliquots (19 times) were injected into the cell. The one set of the site model was used to fit the data to describe the number of binding sites, binding energy as enthalpy and conformational entropy. Moreover, the equilibrium constant for dissociation was calculated using the reciprocal of the association constant.

**Table 1.**
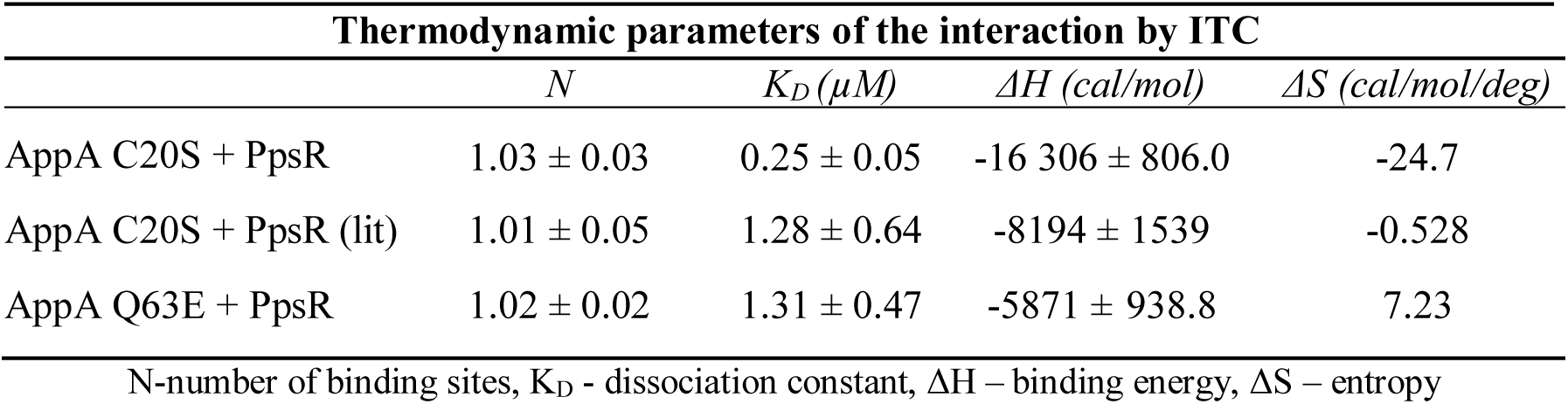
Thermodynamic characterization of the interaction between AppA C20S, Q63E variants and PpsR.

Moreover, we repeated the measurements using the light state mimicry of AppA Q63E in the presence of PpsR. ITC demonstrated that the Q63E variant retains its ability to interact with PpsR. Fitting of the binding isotherms yielded a K_D_ of 1.31 ± 0.47 μM. Complex formation was associated with a favorable binding enthalpic contribution (ΔH= −5871 ± 938.8 cal/mol) and a positive binding entropy change (ΔS= 7.23 cal/mol/deg), indicating that both enthalpic and entropic factors contribute to the interaction (Fig. 2C, Table 1). Such behavior is characteristic of enthalpy-entropy compensation, a common feature of protein-protein interactions in which overall binding affinity is preserved (26–28), despite marked changes in enthalpic and entropic contributions. In the present case, the less favorable binding enthalpy appears to be offset by an increase in entropy, suggesting that complex formation involves a more dynamic and conformationally heterogeneous ensemble with greater structural flexibility (29–32).

These results show that the Q63E substitution does not abolish PpsR recognition, although the thermodynamic signature of the interaction differs from that observed for the C20S variant suggesting a distinct, more flexible conformation.

In order to get more insights into the thermodynamics of the complex formation, we performed DSC measurements to study the thermal stability of AppA–PpsR complex. Figure 3 shows the heat flow changes as a function of the temperature and the melting temperature (T_m_) where 50% of the protein is denatured. In addition, the calorimetric enthalpy (ΔH_cal_) was calculated and the entropy change (ΔS) was determined by calculating the ratio of ΔH_cal_ and T_m_ in Kelvin (K). In DSC measurements, ΔH reflects the energetic cost of protein unfolding and is related to the strength of stabilizing interactions, whereas ΔS describes the increase in conformational disorder upon unfolding, and provides an indirect measure of conformational flexibility. These parameters add insight into the thermodynamic stability and structural organization of proteins and protein complexes (33).

**Figure 3.**
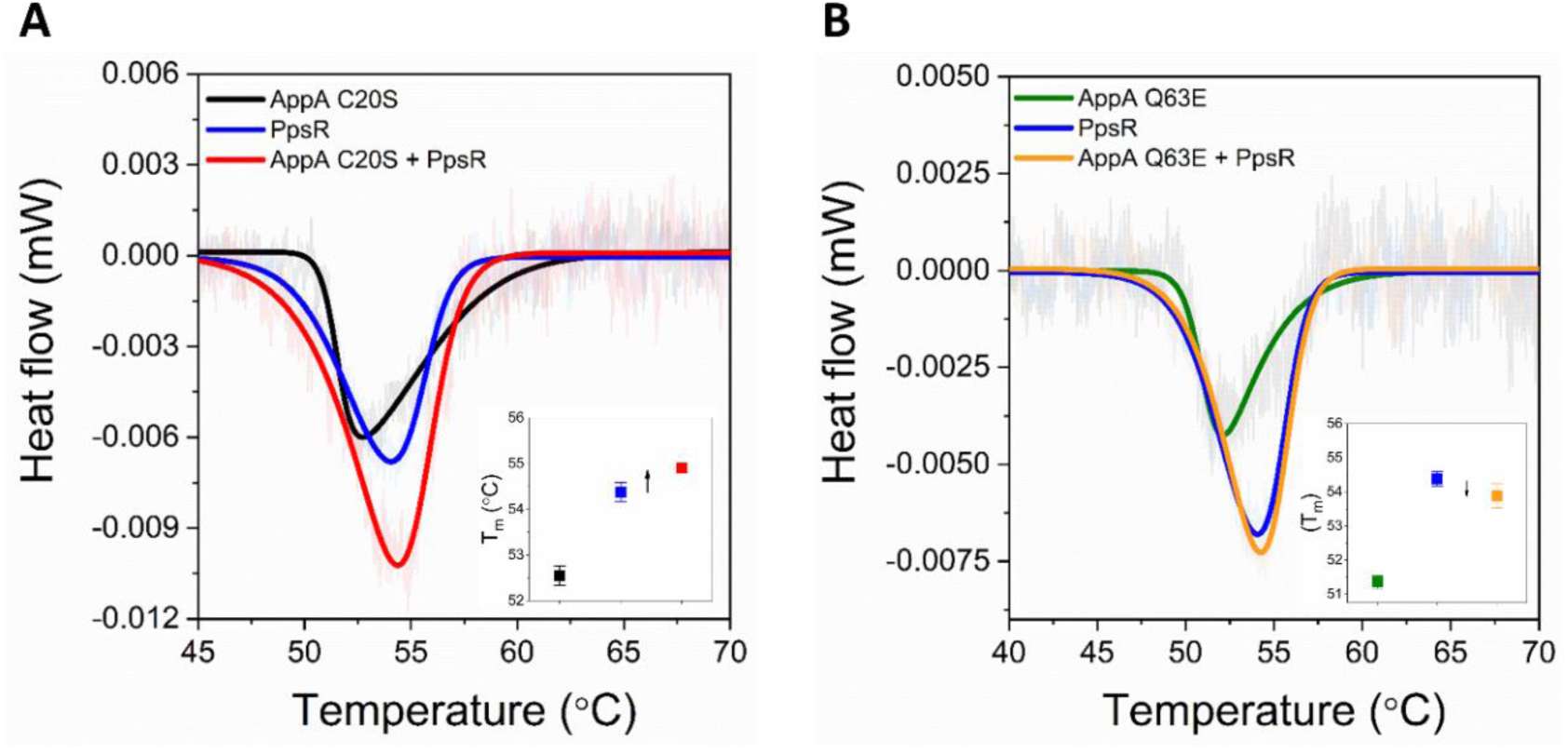
Thermal unfolding of AppA C20S, Q63E, PpsR and their complex measured by DSC. The protein concentration was 2 mg/ml in each of the measurements. (**A**) Thermal denaturation curves of AppA C20S (black), PpsR (blue) and AppA C20S + PpsR (red). Differences in T_m_ values were plotted in inset. (**B**) Thermal denaturation curves of AppA Q63E (olive), PpsR (blue) and AppA Q63E + PpsR (orange). Differences in T_m_ values were plotted in inset. The black arrow indicates the direction of the change of T_m_ in the presence of the mixture.

Thermal unfolding of AppA C20S resulted in T_m_ of 52.5 ± 0.21 °C, and the calculated ΔH_cal_ was 171.3 ± 10.87 KJ/mol, while the ΔS yielded 0.53 ± 0.23 KJ/mol·K (Figure 3A, Table 2). The T_m_ of PpsR resulted in 54.2 ± 0.20 °C and the ΔH_cal_ was 229.8 ± 7.60 KJ/mol, as well as the ΔS was 0.70 ± 0.02 KJ/mol·K (Figure 3A, Table 2). Moreover, we analyzed the heat stability of the AppA C20S–PpsR complex revealing increased T_m_ (54.9 ± 0.09 °C), which is 0.7 °C elevation (Figure 3A inset, arrow) compared to the T_m_ of PpsR. In line with this, the ΔH_cal_ also considerable increased (260.1 ± 8.15 KJ/mol), and the ΔS was greater, as well (0.79 ± 0.15 KJ/mol·K) (Table 2) compared to the individual thermal values of C20S and PpsR. The slight increase in T_m_ indicates enhanced thermal stability of the AppA C20S–PpsR complex. At the same time, the increased unfolding ΔS suggests the presence of additional conformational freedom or structural heterogeneity within the complex (34).

**Table 2.** Thermodynamic characterization of unfolding of AppA C20S, Q63E mutants and PpsR as well as their complex.

| **Thermodynamic parameters by DSC** |  |  |  |
|  | *T<sub>m</sub> (°C)* | *ΔH (KJ/mol)* | *ΔS (KJ/mol\*K)* |
|---|---|---|---|
| AppA C20S | 52.5 ± 0.21 | 171.3 ± 10.87 | 0.53 ± 0.23 |
| AppA Q63E | 51.3 ± 0.19 | 130.7 ± 22.43 | 0.40 ± 0.09 |
| PpsR | 54.2 ± 0.20 | 229.8 ± 7.60 | 0.70 ± 0.02 |
| AppA C20S + PpsR | 54.9 ± 0.09 | 260.1 ± 8.15 | 0.79 ± 0.15 |
| AppA Q63E + PpsR | 53.9 ± 0.35 | 235.4 ± 11.32 | 0.72 ± 0.09 |

T<sub>m</sub>-melting temperature, ΔH – unfolding energy, ΔS – unfolding entropy

AppA Q63E variant displayed lower T_m_ (51.3 ± 0.19 °C), ΔH_cal_ (130.7 ± 32.43 KJ/mol) and ΔS (0.40 ± 0.09 KJ/mol·K) values (Figure 3B, Table 2). The reduced unfolding enthalpy indicates weaker stabilizing interactions within the light-state mimic of Q63E, while the smaller ΔS suggests a lower degree of structural ordering prior to unfolding. Together, these data are consistent with decreased conformational stability of the Q63E compared to C20S variant. In addition, the thermal curve of the AppA Q63E–PpsR complex showed that the T_m_ was 53.9 ± 0.35 °C, which is even smaller with 0.3 °C, than the T_m_ of PpsR itself (Figure 3B). Besides, the calculated thermodynamic parameters (ΔH_cal_= 235.4 ± 11.32 kJ/mol and ΔS= 0.72 ± 0.09 kJ/(mol·K)) (Table 2) were also lower to those reported for AppA C20S–PpsR complex.

Although, ITC measurements demonstrated measurable interaction with altered thermodynamics of binding between AppA Q63E and PpsR, DSC analysis additionally revealed absence of thermal stabilization or altered unfolding behavior of Q63E upon complex formation compared to C20S–PpsR complex, indicating that the interaction does not result in a stable, cooperatively folded complex detectable by DSC.

### Absence of detectable FRET assume structurally more distinct AppA Q63E–PpsR complex formation

FRET is a phenomenon described by Theodor Förster in the late 40’s (Förster, 1946) and it is a very useful tool in fluorescence spectroscopy as it is distant dependent (35). FRET it is a dipole-dipole interaction, and it happens between two fluorescent dyes which overlap spectrally (the fluorescence emission of the donor overlaps with the absorption of the acceptor). The efficiency of energy transfer depends - aside the fluorescence parameters of the applied fluorophores - on the distance between the donor(s) and acceptor(s). In the case of a one donor – one acceptor system the FRET efficiency can be calculated using the following formula:

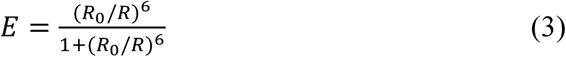

where *R* is the distance between the donor and acceptor, *R_0_* is the distance, when the FRET efficiency is 50%.

This strong distant dependence makes FRET a very efficient technique, for example to check co-localization in fluorescence microscopy. Our presumption was that if AppA and PpsR form a complex, and we label these two proteins with fluorescent dyes, which are FRET donor-acceptor pairs we should be able to measure the FRET efficiency as described in the method part. Based on their spectral properties, we used Alexa 532 dye as donor and Alexa 568 dye as acceptor. As we used maleimide dyes as fluorophores, we basically could label the cysteines of the proteins. In the case of PpsR the Cys^251^ was labelled with Alexa532, and in AppA Cys^110^, Cys^157^, Cys^231^ was labeled with Alexa568 which served as acceptor (Figure 4).

**Figure 4.**
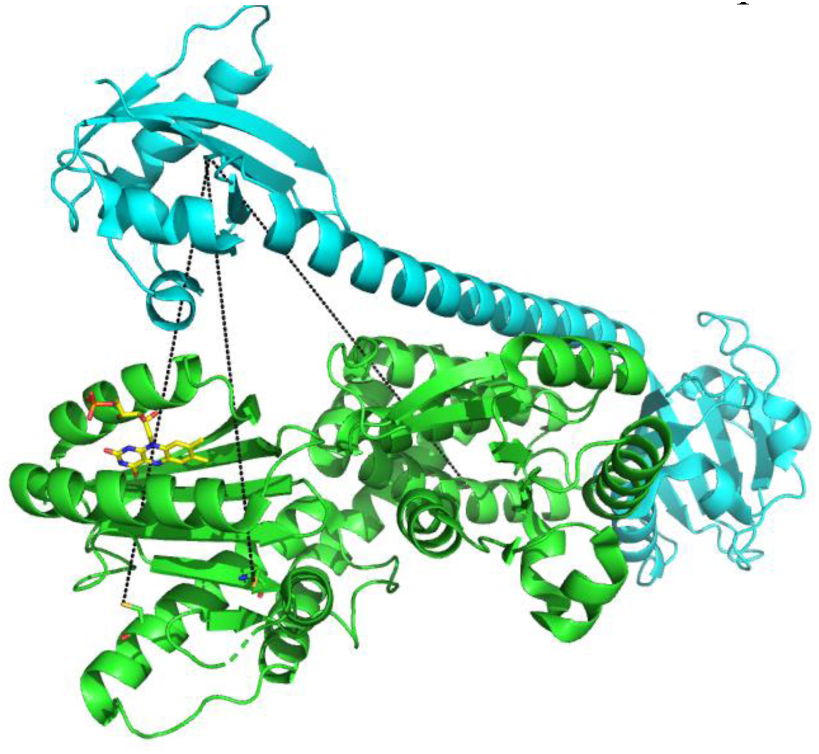
Composite structural model of the AppA–PpsR complex generated in PyMOL using the combination of two experimentally determined PDB structures of AppA ΔC (4HH0) and AppA–PpsR core complex (4HH3), respectively. Dashed lines show the distances between Cys^251^ of PpsR (cyan) and the cysteines (Cys^111^, Cys^157^, Cys^231^) in AppA (green). FAD can be found in the BLUF domain and is shown in yellow.

From point of view of FRET this is a 1 donor – 3 acceptor case. For Alexa532-Alexa568 donor-acceptor pair, we calculated *R_0_*= 53.7 Å. In the case of a 1 donor – multiple acceptor system the calculation of FRET efficiency is modified as follows:

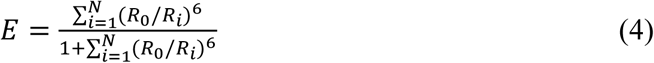

where *R_i_* stands for the individual donor-acceptor distances. The individual distances between the Cys^251^ of PpsR and the labeled cysteines in AppA (Cys^111^, Cys^157^, Cys^231^) are known from the crystal structures 4HH0 and 4HH3 (46.7 Å, 44.9 Å, 48.8 Å) (17), respectively. FRET efficiency can be calculated using these distances and the acceptor labeling ratio, the detailed calculation is presented in by Gennis et al as well as Nyitrai et al, rescpectively (36, 37) . The calculation gives E= 48.3 % if the total acceptor labelling ratio is *f*= 90%.

We calculated the FRET efficiency based on the experimental data using from the donor intensity decrease as well as using the acceptor enhancement approach. In this case, we measured the increase of the acceptor intensity in the presence of the donor. For the calculation we used the intensities measured at 600 nm, and the molar extinction coefficients were *ε_Alexa−568_*(532 *nm*) = 45049 1/(*M* · *cm*) and *ε_Alexa−532_* (532*nm*) = 81000 1/(*M* · *cm*). The calculation gave E= 50.3% which is in good agreement with the value based on the crystal structure (17). This result means that AppA C20S and PpsR form a complex in the dark as expected.

Interestingly, the FRET efficiency did not change upon blue light illumination, even after longer (30 min) irradiation (Figure 5A). This means that the complex did not dissociate directly upon blue light absorption. The lack of changes in FRET efficiency upon blue light illumination is in agreement with the ITC results demonstrating interaction between the light-adapted state of AppA C20S and PpsR. Together, these findings indicate that photoactivation does not directly dissociate the AppA–PpsR complex, but is likely accompanied by more subtle conformational changes within the bound state.

**Figure 5.**
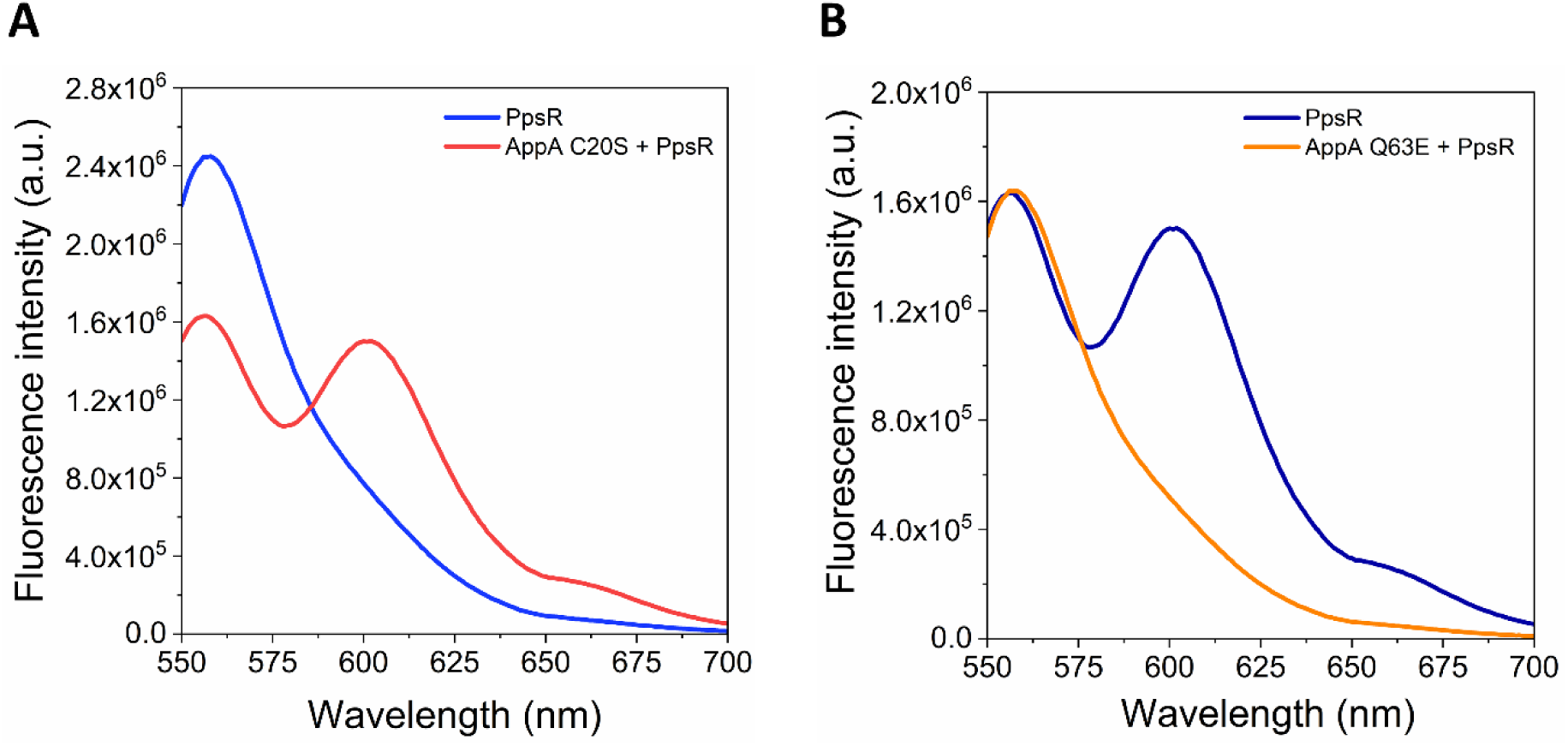
FRET measurements of (**A**) AppA C20S–PpsR and (**B**) AppA Q63E–PpsR. PpsR was labeled with the donor fluorophore Alexa 532 (blue), while both AppA proteins were labeled with the acceptor fluorophore Alexa 568 (red, orange).

To mimic the light-adapted state of AppA, we performed additional FRET measurements using the structurally light-state mimic AppA Q63E. In contrast to the C20S variant, no detectable FRET signal was observed for the Q63E upon addition of PpsR (Figure 5B). Since ITC measurements demonstrated that Q63E retains a binding affinity for PpsR comparable to that of C20S with altered conformational enthalpy and entropy of the interaction, the absence of energy transfer cannot be explained solely by a lack of complex formation.

Rather, FRET results suggest that the relative spatial arrangement of the fluorophore-labeled sites differs substantially and may possess a structurally distinct AppA Q63E–PpsR complex. Considering the strong distance dependence of FRET efficiency, an increased donor-acceptor separation and/or a broader distribution of conformational states may reduce the energy transfer below the detection limit. This interpretation is consistent with DSC experiments, which indicated increased conformational flexibility of Q63E and the absence of complex-induced thermal stabilization, observed for the C20S–PpsR complex.

### AppA Q63E impairs the DNA binding of PpsR

To investigate the effect of AppA C20S and Q63E on the DNA-binding activity of PpsR, steady-state fluorescence anisotropy measurements were performed using Alexa 647-labeled target DNA to determine equilibrium dissociation constants (K_D_). Since fluorescence anisotropy is highly sensitive to changes in molecular size caused by protein-protein or protein-DNA complex formation (38–40), the method allowed us to quantitatively assess the DNA-binding properties of PpsR in the presence of different AppA variants under dark-, and light-adapted states. Accordingly, the experiments were carried out with PpsR as control or in complex with AppA C20S under dark-, light-adapted state, and pre-illuminated conditions, as well as with the light-state mimic AppA Q63E.

The steady-state anisotropy of fluorescently labeled Alexa 647–DNA (1 μM) increased by the addition of an increasing concentration of PpsR (control) as expected for binding interaction. The analysis revealed that the affinity (*K_D_*) of PpsR to DNA is ∼0.89 ± 0.55 μM according to Equation 2 (Figure 6A, black). This K_D_ value is in good agreement with previous findings, where similar micromolar affinity was observed for the PpsR–DNA interaction (11). In the presence of dark-adapted AppA C20S, the AppA–PpsR complex bound the Alexa 647–DNA with a K_D_ of 1.86 ± 0.41 µM (Figure 6A, red). The higher apparent K_D_ observed in the presence of dark-adapted AppA C20S suggests that a significant proportion of PpsR is sequestered in the AppA–PpsR complex, thereby limiting its interaction with the DNA. Upon blue light illumination of AppA C20S–PpsR complex, the DNA-binding affinity of PpsR increased moderately, resulting in a K_D_ of 1.38 ± 0.34 µM (Figure 6A, blue). Since this K_D_ value falls between those obtained for PpsR alone and the dark-adapted AppA C20S–PpsR complex, the data indicate that photoactivation shifts the equilibrium from the AppA–PpsR complex toward DNA-bound PpsR, leading to an increased DNA-binding propensity. However, the magnitude of the effects remain moderate.

**Figure 6.**
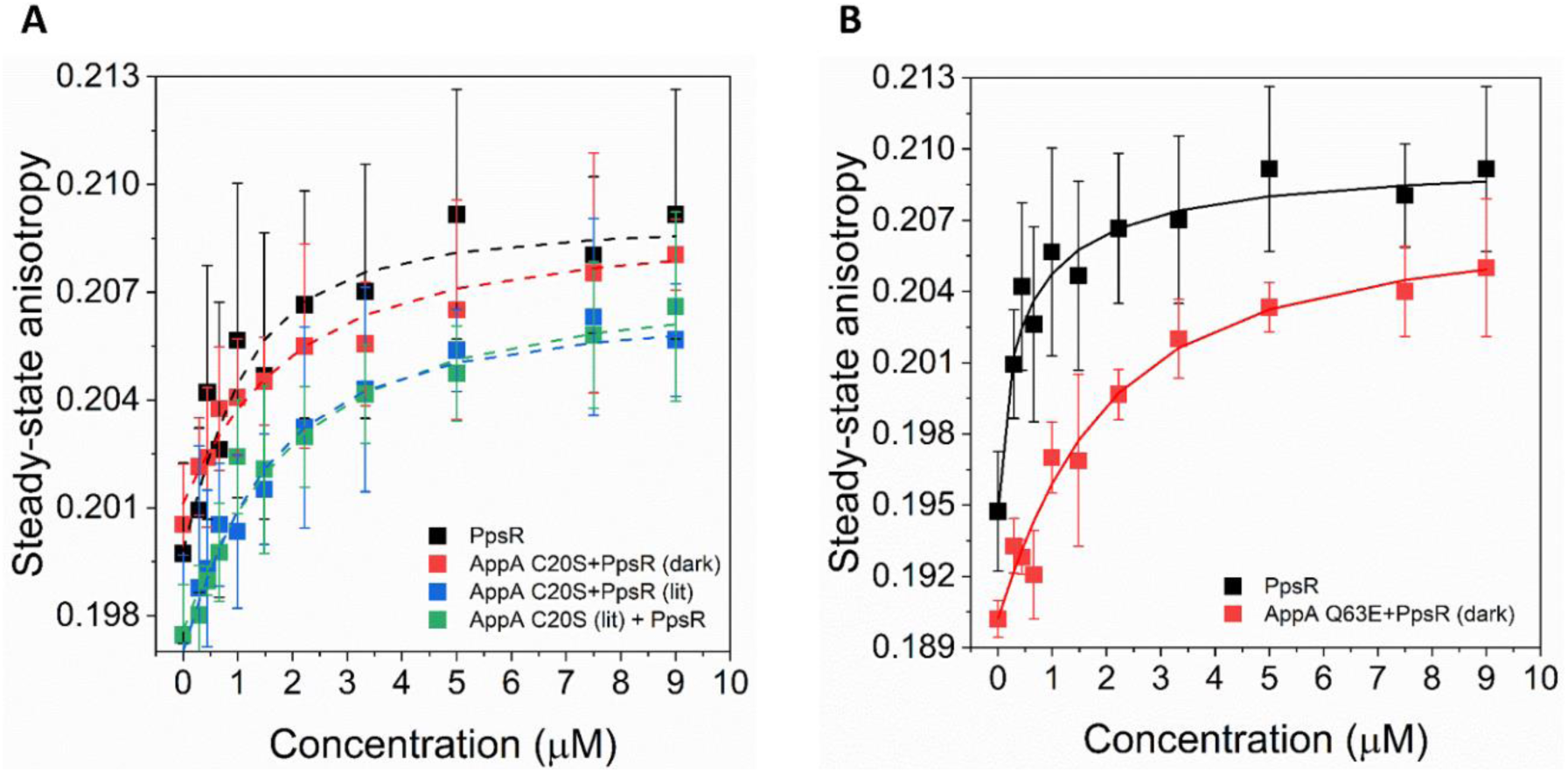
Steady-state fluorescence anisotropy of Alexa 647-DNA to investigate PpsR binding to DNA in the absence and (**A**) presence of AppA C20S under dark-, and light-adapted conditions, as well as (**B**) Q63E variants. Steady-state anisotropy of 1 µM Alexa 647-DNA was measured in the absence and presence of increasing concentration of PpsR. The concentration values on the x axis denotes for PpsR, either it is alone or in complex with AppA. When AppA–PpsR_2_ complex was measured the stochiometry of the concentrations were 1:2 (5:10 µM) AppA, PpsR, respectively. The lines shows the fit to the data according to Equation 2.

Notably, ITC measurements support no complete dissociation (weakened K_D_ with altered and interaction thermodynamics) of the AppA C20S–PpsR complex upon illumination (Figure 2B, Table 1). Furthermore, the persistence of FRET after photoactivation indicated that the AppA C20S and PpsR remained associated. Therefore, the enhanced DNA affinity observed in the anisotropy measurements is more consistent with a light-induced possible conformational reorganization of the AppA–PpsR complex than its full dissociation. Such a rearrangement may expose or increase the accessibility of the DNA-binding surfaces of PpsR while preserving the overall protein-protein complex. An even slightly stronger DNA-binding affinity was observed when AppA C20S was illuminated with blue light prior to PpsR addition. Under these conditions, the measured K_D_ decreased further to 1.21 ± 0.38 µM (Figure 6A, green). Light-induced anisotropy measurements indicated that either light-adapted AppA C20S in complex with PpsR or pre-illuminated one binds with similar, overlapping affinity. The comparable DNA-binding affinities observed for pre-illuminated AppA C20S and the illuminated C20S–PpsR complex suggest that photoactivation promotes PpsR binding to DNA to a similar extent regardless of whether illumination occurs before or after complex formation.

In the case of AppA Q63E, the steady-state anisotropy resulted in a substantially weaker DNA-binding affinity yielding a K_D_ of 2.76 ± 0.76 µM (Figure 6B). This markedly higher K_D_ value obtained for the AppA Q63E–PpsR complex indicates a stronger inhibition of PpsR-DNA binding compared to the dark-adapted AppA C20S–PpsR complex. Although, ITC measurements revealed comparable AppA–PpsR binding affinities for the two complexes, the observed difference in DNA-binding behavior of PpsR is unlikely to arise from altered complex formation. Instead, the Q63E substitution appears to may modify the conformational properties of the AppA–PpsR assembly, resulting in a structural state that is less compatible with productive DNA recognition by PpsR.

To further investigate the effect of AppA on the DNA-binding activity of PpsR, electrophoretic mobility shift assays (EMSA) were performed using a 66-bp DNA fragment containing the PpsR-binding region of the *pucI* promoter. The assays were carried out with 20 nM DNA probe, 6 μM AppA C20S and Q63E, and increasing concentrations of PpsR (0.8-3.2 μM) (Figure 7). The experiments were designed to evaluate PpsR binding to its target DNA in the presence of dark-, and light-adapted AppA C20S, as well as the light-state mimic of AppA Q63E. Figures 7A and 7B show EMSA analyses performed with dark-, and light-adapted AppA C20S, respectively, whereas Figure 7C presents the corresponding data for AppA Q63E. In all panels, lanes 1 and 2 served as controls lacking PpsR, while lanes 3-8 contained increasing concentrations of PpsR.

**Figure 7.**
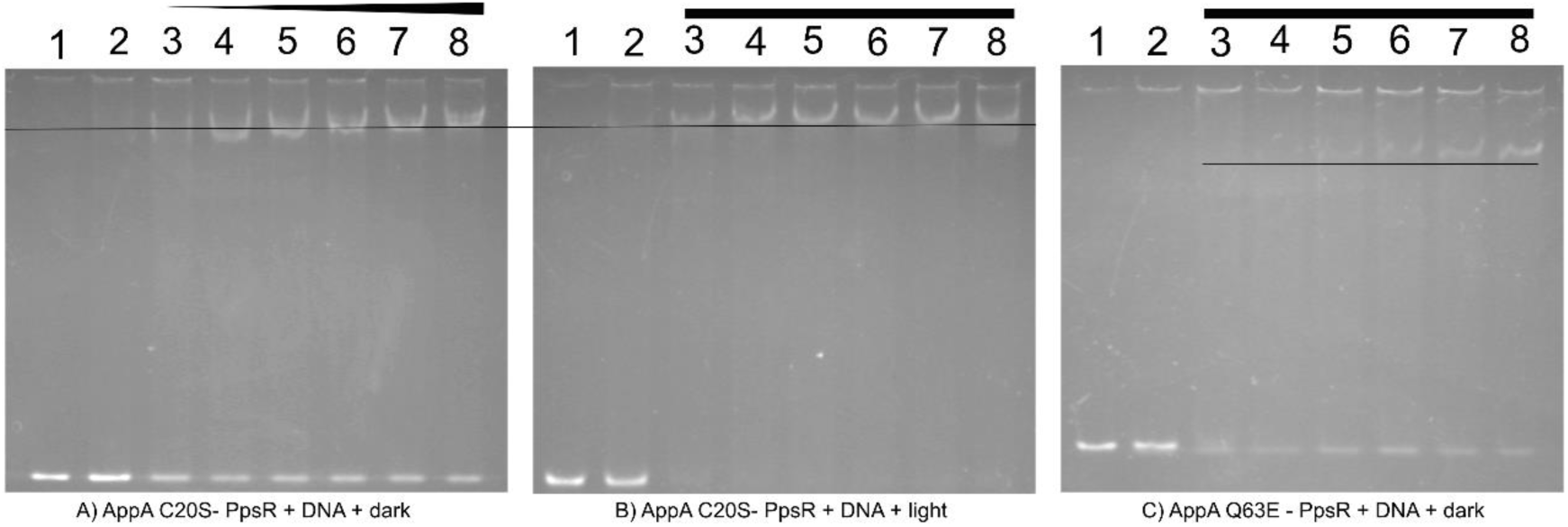
EMSA assay to test the specific DNA binding affinity of AppA C20S–PpsR and AppA Q63E–PpsR complex. **A, B** and **C** represent polyacrylamide Gel stained with Gelgreen dye. **A** and **B** represent AppA C20S–PpsR complex formation under dark and light conditions and **C** represents AppA Q63E–PpsR complex in dark conditions. Lanes 1-8 contain 20nM DNA probe. Lane 1 contains no protein. Lane 2-8 contains 6 μM AppA C20S. Lane 3-8 contains 0.8, 1.2, 1.6, 2, 2.4, 3.2 μM of PpsR. Thin dark line is used for the readers to compare the shifts in DNA bands in different reaction conditions. The top black flat triangle represents increasing band shifts with respect to increasing PpsR concentration. While thin black rectangle on **B** and on **C** represents no shift in the DNA bands due to increasing PpsR concentration.

In both, the dark-, and light-adapted AppA C20S samples, increasing concentrations of PpsR resulted in progressive retardation of the DNA probe, confirming formation of PpsR-DNA complexes. However, a clear difference was observed between the dark- and light-adapted states. In the dark-adapted sample (Figure 7A), the extent of DNA shifting gradually increased with increasing PpsR concentration, indicating a concentration-dependent formation of DNA-bound PpsR complexes. In contrast, under illuminated conditions (Figure 7B), the shifted DNA bands appeared at lower PpsR concentrations and remained largely unchanged across the concentration range examined, suggesting enhanced DNA-binding efficiency in the presence of photoactivated AppA C20S.

The AppA Q63E variant was analyzed only under dark conditions because its light-mimicking character renders light treatment unnecessary. As shown in Figure 7C, the migration pattern of the DNA-protein complexes closely resembled that observed for illuminated AppA C20S, as in the dark state we did not see similar concentration dependent upward shifts of the DNA bands like that in the Figure 7A, rather, the bands stayed at the same level like the light state of AppA C20S–PpsR interaction with DNA. However, it is to be noted that the band intensities were not found to be the same like that of AppA C20S–PpsR in case of AppA Q63E–PpsR complex rather, band intensity increased progressively with increasing concentrations of PpsR, indicating that DNA binding remained dependent on PpsR concentration. These observations are corroborated the steady-state anisotropy measurements, which demonstrated a reduced apparent DNA-binding affinity for the AppA Q63E–PpsR complex. Together, the anisotropy and EMSA data indicate that the Q63E substitution partially reproduces the functional consequences of AppA photoactivation while likely stabilizing a distinct conformational state that more effectively impairs productive DNA recognition by PpsR.

## Conclusion

The AppA Q63E mutant has been regarded as a constitutive mimic of the light-adapted state, therefore it has been widely used to investigate BLUF-mediated signal transduction (18, 20, 21). Despite extensive structural and spectroscopic characterization, its impact on AppA–PpsR complex formation and regulatory function has remained unclear. In this work, we combined ITC, DSC, FRET as well as steady-state anisotropy and EMSA as functional approaches to determine how the Q63E substitution influences AppA–PpsR complex and to evaluate the extent to which it reproduces the properties of the native photoactivated state of AppA.

ITC measurements showed a considerable weakening (∼5-fold) in the binding affinity between C20S and PpsR with altered interaction thermodynamics (Figure 2 A and B, Table 1), suggesting that the complex did not dissociate, but conformational changes altered the complex. AppA Q63E interacts with PpsR with identical micromolar affinity, which is comparable to that of the light-adapted C20S. The lack of complex disruption for C20S–PpsR under light-state and the identical binding affinities between C20S and Q63E are in line with previously published data by Winkler et al (17). Despite, the thermodynamic signature of Q63E binding to PpsR was markedly different. The favorable binding enthalpy was substantially reduced by -2323 cal/mol, suggesting a loss or weakening of specific intermolecular interactions and an increase in conformational flexibility upon complex formation. Notably, for the Q63E–PpSR complex this enthalpic penalty was compensated by increasingly favorable entropy contributions with a positive 6.7 cal/mol/deg difference in ΔS value compared to light-adapted AppA C20S (Figure 2C, Table 1). The observed thermodynamic signature suggests that photoactivation does not simply disrupt the AppA–PpsR interaction but rather shifts it toward a more dynamic and flexible binding ensemble. Consistent with this model, the Q63E substitution partially reproduces key energetic features of the light-adapted state of C20S, although it does not fully recapitulate the native photoactivated conformational landscape.

The DSC experiments supported the interpretation of the dark-adapted results of ITC, since in this case only dark-state measurements of AppA could be carried out. In control experiments, the thermal stability of the AppA Q63E dropped by 1.2 °C indicating less thermodynamic stability, which means more flexible conformation compared to C20S. In one hand, the dark-adapted AppA C20S–PpsR complex exhibited slightly increased thermal stability (Figure 3A, Table 2). On the other hand, the light state mimic Q63E–PpsR complex did not exhibit enhanced thermal stability. The melting temperature slightly decreased, unfolding enthalpy and entropy of AppA Q63E–PpsR remained identical within experimental uncertainty (Figure 3B, Table 2). These findings indicate that complex formation with the Q63E does not provide the additional stabilizing intermolecular interactions, promoting an altered and less stabilizing mode of interaction with PpsR, which is in good agreement our ITC results (Figure 2C, Table 1).

The FRET measurements further corroborated our calorimetric findings. The dark-adapted state of AppA C20S–PpsR complex produced efficient energy transfer (E= 48.3 %), consistent with the crystallographically defined arrangement of the proteins (17). The FRET efficiency did not change upon blue-light illumination, even after 30-minute irradiation (Figure 5A), suggesting the lack of complex dissociation directly upon blue light absorption, which is supported by the ITC (Figure 2.B, Table 1.) For the AppA Q63E–PpsR, no detectable FRET signal was observed for the complex. Since ITC clearly demonstrated complex formation (Figure 2C, Table 1), the lack of FRET cannot be attributed to loss of binding. Instead, it suggests an altered spatial organization of the interacting partners, increased donor-acceptor separation, and/or a broader ensemble of conformational states in the Q63E-containing complex.

In addition, the functional consequences of these structural differences were revealed by steady-state fluorescence anisotropy and EMSA experiments. The anisotropy results revealed that the dark-adapted C20S–PpsR complex reduced the apparent DNA-binding affinity of PpsR with a decreased K_D_ of ∼1 µM compared to PpsR–DNA binding (Figure 6A, black, red), while photoactivation before/after addition of PpsR partially restored DNA binding (K_D_ decreased with ∼0.5 µM) within experimental uncertanty (Figure 6A, blue, green). This observation agrees with the ITC and FRET results, which demonstrated that light-adapted AppA C20S remains associated with PpsR but adopts an altered conformational state. This finding supports the model of Winkler et al. (17), in which light triggers structural reorganization of the AppA–PpsR–DNA ternary complex without complete AppA–PpsR dissociation. Interestingly, in the presence of Q63E, the DNA-binding affinity of PpsR markedly decreased with a K_D_ of ∼1.8 µM compared the the affinity of DNA–PpsR (Figure 6 B). The Q63E appears to drive the AppA-PpsR complex into an alternative conformational state that differs from the native light-adapted assembly and may exhibits reduced compatibility with productive DNA binding by PpsR. Although the Q63E mutant reproduced several EMSA characteristics of the photoactivated AppA C20S complex, its concentration-dependent DNA-binding behavior and distinct functional profile indicate that it occupies a structurally different regulatory state (Figure 7C).

Comprehensively, our findings reveal that the AppA Q63E variant preserves PpsR recognition despite the mutation being located within the β5-sheet of the BLUF domain. The nearly identical binding affinities indicate that the PpsR-binding interface in the SCHIC region of AppA remains largely functional, whereas the altered enthalpic and entropic contributions point to substantial changes in the conformational dynamics of Appa Q63E–PpsR complex formation. The Q63E mutation appears to trap AppA in a distinct, highly dynamic ligh-state-like conformation with altered regulatory properties. These results showed a remarkable difference compared to the widespread assumption that Q63E faithfully represents the physiological light-adapted state and highlight the importance of distinguishing mutation-induced and light-induced activation mechanisms in BLUF photoreceptors.

## Author contributions

A.L. and E.T. conceived the study. N.K expressed and purified the protein constructs. E.T., P.K., SZ.B., B.B., A.L., designed and performed experiments. E.T., P.K., B.B., A.L., are involved in the data analysis. E.T., A.L., P.K. wrote the first draft of the manuscript. E.T., P.K, Sz.B., N.K., B.B., A.L., reviewed the manuscript. All authors were responsible for the final version of the manuscript.

## Acknowledgements

E.T was was supported by the University of Pécs, Medical School, Dr. Szolcsányi János research fund (KA-2026-13). We are grateful for financial support from the Hungarian National Research and Innovation Office in the frame of the 2024-1.2.3-HU-RIZONT-2024-00063 grant (A.L.).

The authors have no conflicts of interest to declare that are relevant to the content of this article.

